# Muscle regeneration is elevated in both non-inflamed and inflamed muscles in FSHD

**DOI:** 10.64898/2026.12.11.773264

**Authors:** Elise N. Engquist, Diksha Padwal, Anna Greco, Leo A.B. Joosten, Baziel G.M. van Engelen, Christopher R.S. Banerji, Peter S. Zammit

**Author notes:** Corresponding Author: P. S. Zammit.

## Abstract

Facioscapulohumeral muscular dystrophy (FSHD) is an autosomal dominant myopathy with an estimated prevalence of ∼5/100,000. FSHD involves progressive muscle weakness and wasting, typically initiating in facial muscles and progressing to shoulder girdle and lower limbs. Skeletal muscle repairs in response to tissue damage with activation of the resident stem cell population, called satellite cells. Muscle biopsies from FSHD-affected individuals contain such regenerating muscle myofibres.

To further understand satellite cell activity and muscle regeneration in FSHD muscle at different stages of disease progression, we examined muscle biopsies collected from both non-inflamed (TIRM**^−^**) and inflamed (TIRM**^+^**) muscles from the same FSHD-affected individuals. Analysis revealed no significant difference in the percentage of slow Type I, fast Type II and hybrid muscle fibre types in FSHD muscle compared to muscles from separate unaffected individuals. However, the percentage of regenerating myofibres were increased in both non-inflamed and inflamed FSHD muscle compared to controls. The number of satellite cells was increased in inflamed FSHD muscles but unchanged from controls in non-inflamed FSHD muscle. This work demonstrates that muscle regeneration is elevated in both seemingly grossly unaffected non-inflamed FSHD muscles, as well as those with active pathology. FSHD muscles with active pathology also contain more muscle satellite cells.

## Introduction

Facioscapulohumeral muscular dystrophy (FSHD) is an autosomal dominant myopathy that involves progressive muscle weakness and loss of muscle mass, typically initiating in the facial muscles and progressing to the shoulder girdle and lower limbs (Rijken et al., 2014; Tawil et al., 2014). FSHD prevalence is estimated to be approximately 5/100,000 (Deenen et al., 2025), and while clinical presentation is typically in the second or third decade of life, FSHD-affected individuals are highly heterogenous in terms of age of onset and rate of progression (Wood-Allum et al., 2004).

There are two sub-types of FSHD: FSHD1 (OMIM 158900) accounts for ∼95% of affected individuals, and FSHD2 (OMIM 158901) the remaining ∼5%. While genetically distinct, both subtypes result in hypomethylation of the D4Z4 macrosatellite region on chromosome 4q35 (Hewitt et al., 1994; Lemmers et al., 2019; van Deutekom et al., 1993; Wijmenga et al., 1992). Such epigenetic deregulation allows transcription of a retrogene encoded within each D4Z4 unit called Double homeobox 4 (DUX4) (Belayew et al., 2025; Dixit et al., 2007; Gabriëls et al., 1999; Lemmers et al., 2010; Snider et al., 2010). Transcription of *DUX4* from the distal-most D4Z4 unit, in combination with a permissive 4qA haplotype supplying a polyA signal in an exon 3, stabilizes *DUX4* pre-mRNA, enabling translation of DUX4 protein (Lemmers et al., 2007; Vanderplanck et al., 2011). DUX4 is a pioneer transcription factor involved in zygotic genome activation during the cleavage-stage (Hendrickson et al., 2017). After this early embryonic role, *DUX4* is tightly epigenetically repressed in somatic tissues. Aberrant DUX4 gain-of-function in FSHD-affected individuals is thought to drive disease pathology (Banerji and Zammit, 2021; Greco et al., 2020; Lemmers et al., 2010).

Ectopic expression of DUX4 impairs myogenesis and causes cell death both *in vitro* (Banerji, 2020; Bosnakovski et al., 2018; Bosnakovski et al., 2008; Heher et al., 2022; Knopp et al., 2016; Kowaljow et al., 2007; Vanderplanck et al., 2011) and *in vivo* (Bosnakovski et al., 2017a; Giesige et al., 2018; Jones et al., 2020; Pakula et al., 2019). Numerous pathological mechanisms have been suggested to explain the effects of DUX4, including a link to p53-dependent apoptosis (Wallace et al., 2010), activation of an epigenetic stem-cell like program (Knopp et al., 2016), mitochondrial dysfunction (Banerji et al., 2019; Heher et al., 2022; Turki et al., 2012), increased exposure and/or susceptibility to oxidative stress (Denny and Heather, 2017; Dmitriev et al., 2016; Heher et al., 2022; Laoudj-Chenivesse et al., 2005; Macaione et al., 2007), interference with Paired Box 7 (PAX7) (Banerji et al., 2017; Bosnakovski et al., 2017b; Bosnakovski et al., 2008), and alterations in RNA splicing (Campbell et al., 2023; Engquist et al., 2024b; Jagannathan et al., 2016; Rickard et al., 2015). However, the precise mechanism(s) through which DUX4 drives muscle pathology remains unclear.

Intriguingly, phylogenetic studies have shown that the homeodomains of DUX4 share a high degree of sequence homology with that of the transcription factors PAX7 and PAX3 (Banerji et al., 2017; Bosnakovski et al., 2017b; Bosnakovski et al., 2008). PAX7 and PAX3 are closely related myogenic regulators that play key roles during developmental and post-natal myogenesis, as well as in adult muscle regeneration (Goulding et al., 1991; Jostes et al., 1990; Lepper et al., 2011; Sambasivan et al., 2011). PAX7 is regarded as the master regulator of muscle satellite cells, which is the resident stem cell population responsible for muscle regeneration in response to injury and disease (Forcina et al., 2019; Relaix and Zammit, 2012). Satellite cells are mitotically quiescent in mature muscle (Schultz et al., 1978), but are activated in response to muscle damage to undergo extensive rounds of cell division, generating a population of proliferating myoblast progenitors. These ultimately differentiate and fuse into existing myofibres to repair, or fuse together to generate new myotubes to replace lost tissue, while others self-renew to maintain the stem cell pool (Collins et al., 2005; Relaix and Zammit, 2012; Zammit et al., 2004). Muscle regeneration is carefully coordinated, including by responses to injury and disease such as inflammation via macrophages and FAPs (Forcina et al., 2020).

In addition to sequence homology between DUX4 and PAX7 homeodomains (Banerji et al., 2017; Bosnakovski et al., 2017b; Bosnakovski et al., 2008), substitution of one or both of the DUX4 homeodomains with the PAX3 and/or PAX7 homeodomain induces cell death and impairs myogenesis at levels similar to the native DUX4 protein, indicating a large degree of functional interchangeability (Bosnakovski et al., 2017b). Co-expression of both DUX4 and PAX7 reduces the ability of each to induce their respective target gene activation programs (Banerji et al., 2017), and over-expression of Pax7 and Pax3 in mouse myoblasts can partially alleviate DUX4-induced cytotoxicity (Bosnakovski et al., 2008). Additionally, repression of PAX7 target gene regulation is a robust FSHD biomarker across several independent cohorts of FSHD-affected individuals (Banerji, 2020; Banerji and Zammit, 2019). Finally, transplantation of DUX4-inducible primary satellite cells into the muscle of *mdx* mice has demonstrated that *DUX4* expression in satellite cells dramatically impairs their ability to contribute to muscle regeneration (Dandapat et al., 2014).

We have previously shown active muscle regeneration in FSHD (Banerji et al., 2020). To now assess satellite cells and muscle regeneration in FSHD muscle at different stages of pathology, we examined MRI-guided muscle biopsies collected from both non-inflamed (TIRM**^−^**) and inflamed (TIRM**^+^**) muscles from the same FSHD-affected individuals, alongside those from unaffected controls. Muscle fibre type analysis revealed no significant difference in the percentage of slow type I, fast type II or hybrid myofibres in FSHD muscle compared to controls. However, the percentage of regenerating myofibres was increased in FSHD compared to controls: both in non-inflamed muscle, despite the absence of acute inflammation, and in inflamed FSHD muscle. Finally, we observed an increased number of PAX7-containing satellite cells in inflamed FSHD muscle. This work demonstrates that muscle regeneration is elevated in both non-inflamed FSHD muscles, as well as those with clear gross pathology, with inflamed FSHD muscle also containing more satellite cells.

## Materials and Methods

### FSHD and control cohort

We considered data from 32 individuals: 24 FSHD-affected individuals (n=23 FSHD1 and n = 1 FSHD2) and 8 unrelated unaffected control individuals, all investigated between 2019-2021 at the Radboud University Medical Center (Nijmegen, The Netherlands) Neurology Outpatient clinic as described previously (Banerji et al., 2023). Subjects provided written informed consent, and the study received regional medical ethical committee approval (CMO Arnhem-Nijmegen).

Clinical data collected included: age of onset, FSHD type, D4Z4 repeat length, disease duration, and lower limb fat fraction (LLFF) assessed by MRI. FSHD-affected individuals underwent muscle power assessment via the MRC sum score (Kleyweg et al., 1991), in which muscle power grade (rated 0 (paralysis) to 5 (normal strength) per muscle) was assessed for the same 6 muscle groups both on the left and right side, giving a sum score out of 60. FSHD-affected individuals also underwent three additional clinical assessments: (1) the Ricci score (Ricci et al., 2016), which ranges from 0-10 (0=no symptoms, 10=wheelchair bound) and assumes a typical progression of muscle weakness descending from face to legs. (2) the Lamperti score (Lamperti et al., 2010), a 0-15 severity scale (0=low, 15=high) which independently evaluates weakness of 6 muscle regions affected in FSHD to better account for atypical cases. (3) maximum voluntary contraction (MVC) of tibialis anterior when able.

We have previously analysed clinical variables and age and sex distributions in this dataset, showing Ricci, Lamperti and MRC sum scores are elevated in older, male FSHD-affected individuals (Banerji et al., 2023). FSHD-affected individuals who underwent muscle biopsy were significantly older than controls and showed a male sex bias (Banerji et al., 2023). A full overview of clinical data collected is provided in our previous publication (Banerji et al., 2023).

The muscle biopsies from the unrelated unaffected control individuals (n = 8) and FSHD TIRM**^−^** are all from the vastus lateralis (except for 1 FSHD vastus intermedius) (n = 24). Inflamed TIRM**^+^** FSHD muscle samples (n = 22) are derived from a variety of leg muscles: 13 gastrocnemius medialis, 1 gastrocnemius lateralis, 2 tibialis interior, 2 vastus lateralis, 2 extensor digitorum longus, 1 sartorius and 1 rectus femoris.

### Immunolabeling

Cryosections of human muscle samples from unaffected controls or FSHD-affected individuals were washed in Hank’s Balanced Salt Solution (HBSS) and incubated in HBSS + AlexaFluor 647 conjugated wheat germ agglutinin (WGA) (1:50, ThermoFisher W32466) for 10 mins at room temperature in the dark. Cryosections were then washed in PBS, permeabilized in PBS + 0.5% Triton for 10 minutes at room temperature.

For PAX7 immunolabelling, cryosections were incubated for 1 hour at room temperature in blocking solution consisting of PBS + 5% goat serum + 2% BSA + 0.1% Triton, followed by overnight incubation at 4°C in blocking solution + DSHB PAX7-s (AB_528428) at a concentration of 1:5. For fibre type co-immunolabelling, cryosections were blocked in PBS + 10% goat serum + 10% BSA and incubated overnight at 4°C in a primary antibody solution of PBS + 0.5% goat serum + 0.5% BSA and three primary antibodies from the Developmental Studies Hybridoma Bank (DSHB): BA-F8 (AB_10572253) at 1:100 for slow Type 1 (*MYH7*), DSHB N3.36 (AB_528380) at 1:3 for fast Type IIA (*MYH2)* and neonatal (*MYH8)*, and DSHB F1.652 (AB_528358) at 1:3 for regenerating myofibres (*MYH3)*.

After PAX7 immunolabelling, cryosections were washed in PBS and incubated in PBS + 1:400 anti-mouse AF488 (ThermoFisher A28175) for 1 hour at room temperature in the dark. For MyHC co-immunolabeling, secondary antibodies used were PBS + 1:400 anti-mouse IgG2b AF350 (ThermoFisher A-21140), 1:400 anti-mouse IgG1 AF488 (ThermoFisher A-21121) and 1:400 anti-mouse IgM AF594 (ThermoFisher A-21044). Cryosections were then washed in PBS, incubated in 10 µg/mL Hoechst33342 for 10 mins at room temperature, washed 3x in PBS, and mounted with Ibidi mounting solution (Ibidi 50001). Entire sections were imaged on a Zeiss AxioScan Z1 Automated Slide Scanner at 20x magnification. All image analysis and quantification was performed in ImageJ.

### Statistical analyses

For regression analysis, non-inflamed (TIRM**^−^**) muscles were from the vastus lateralis biopsies and inflamed (TIRM**^+^**) muscles were from the gastrocnemius biopsies. Linear regression models were fitted to assess differences in fibre type percentage and Feret diameter between control, non-inflamed (TIRM**^−^**) and inflamed (TIRM**^+^**) muscle for each fibre type (Type 1, Type 2, hybrid and regenerating fibres). Separate models were fitted for disease condition (FSHD versus control), Ricci score and Lamperti score as the predictor of interest. Each model was adjusted for both age at examination, and gender. Residual normality was assessed with the Shapiro–Wilk test and Q–Q plots; models were refitted as generalised additive models (GAM) (mgcv v1.9.4) with the same linear predictors when the normality assumptions were violated. The Tweedie distribution family was used for GAM, which was required for regenerative fibre percentage (TIRM**^−^**: condition, Lamperti; TIRM**^+^**: condition), hybrid fibre percentage (TIRM**^−^**: condition, Ricci, Lamperti; TIRM**^+^**: condition, Lamperti), Type 2 fibre diameter (TIRM**^−^**: Lamperti) and regenerating fibre diameter (TIRM**^+^**: condition, Ricci, Lamperti).

For regression analysis of PAX7-containing nuclei, TIRM**^−^** muscles were the vastus lateralis biopsies, and all TIRM**^+^** muscles were included except a singe soleus. PAX7-containing nuclei were fitted with GAM to assess differences between control and TIRM status adjusting for age at examination and gender. P-values were adjusted with the Benjamini–Hochberg procedure within each set of models reported together, and an adjusted p < 0.05 was considered significant. Normality tests for the regression analysis are supplied as Supplementary Figures 1-5.

To compare fibre type percentage and Feret diameter (Type 1, Type 2, hybrid and regenerating fibres) between TIRM**^−^** and inflamed TIRM**^+^** muscle biopsies from the same patient, a paired t-test was performed for each fibre type (Type 1, Type 2, hybrid and regenerating fibres). TIRM**^−^** muscles were vastus lateralis biopsies, and all TIRM**^+^** muscles except soleus. The Shapiro–Wilk test was applied to test for normality. Paired t-tests were used where the differences were normally distributed. The Wilcoxon signed-rank test was employed for hybrid and regenerating fibre percentages, where data was not normally distributed. P-values from the eight comparisons were adjusted with the Benjamini–Hochberg procedure.

## Results

### Percentage of Type I and Type II muscle fibres in FSHD are unchanged

We first examined the muscle fibre types by co-immunolabelling muscle cryosections from control, FSHD TIRM**^-^** and TIRM**^+^** for slow Type I, fast Type II and embryonic MyHC (eMyHC) to determine the proportion of each, as well as hybrid Type I/II muscle fibre types. Cryosections were also stained with wheat germ agglutinin (WGA) to discern individual muscle fibre profiles (Figure 1A). The percentage of Type I, Type II and hybrid muscle fibres on each section was then determined (Figure 1B).

**Figure 1:**
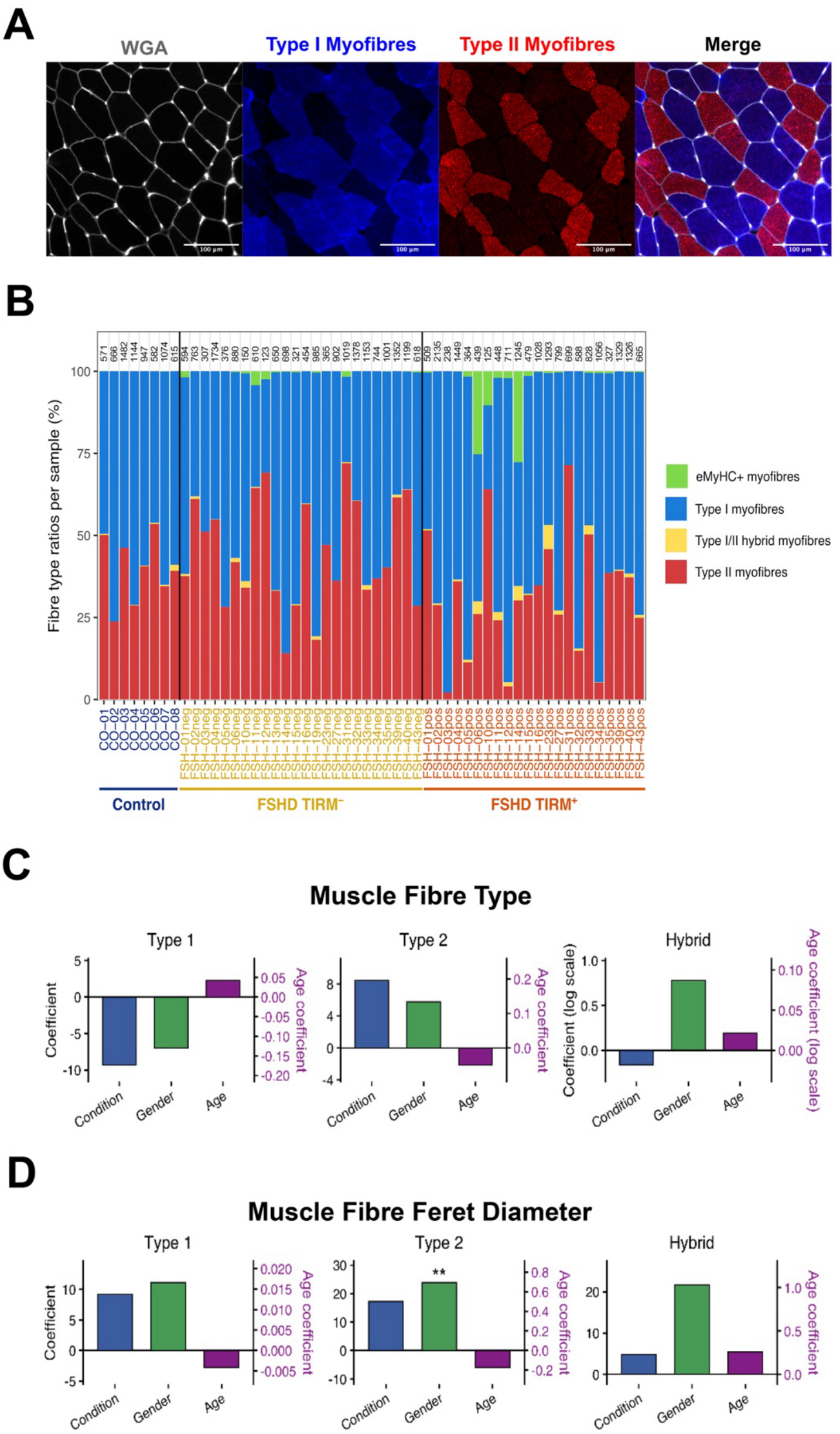
Type I, Type II, and Type I/II hybrid myofibre percentage is unchanged in FSHD muscle. **(A)** Representative image of a non-inflamed (TIRM**^−^**) FSHD vastus lateralis muscle section stained with wheat germ agglutinin (WGA: white) to delimit individual muscle fibres, and co-immunolabeled to detect slow Type I myofibres (blue) and fast Type II myofibres (red). Scale bar is ∼100 μm. **(B)** Bar graph displaying the percentage of myofibres containing either Type I MyHC, Type II MyHC, both Type I and Type II MyHC (hybrid) or embryonic MyHC (eMyHC) per muscle biopsy. Total number of muscle fibres detected per biopsy is given at the top of each bar. All control (n=8) and FSHD TIRM**^−^** are vastus lateralis (n=23) except for n=1 vastus intermedialis (FSH-MR-015). For the TIRM**^+^** muscle biopsies, there were n=14 gastrocnemius, n=2 extensor digitorum longus (FSH-MR-02 and 012), n=2 tibialis anterior (FSH-MR-032 and 034), n=2 vastus lateralis (FSH-MR-01 and 15), n=1 sartorius (FSH-MR-014) and n=1 rectus femoris (FSH-MR-023). **(C)** Bar plots show standardized regression coefficients (β) from linear models of fibre type percentage as a function of condition (FSHD vs. control), individual’s age at examination and gender, fitted separately for Type 1, Type 2, and hybrid fibres in non-inflamed (TIRM**^−^**) vastus lateralis biopsies. **(D)** Bar plots show standardized regression coefficients (β) from linear models of mean Feret diameter as a function of condition (FSHD vs. control), individual’s age at examination, and gender, fitted separately for Type 1, Type 2, and hybrid fibres in non-inflamed (TIRM**⁻**) vastus lateralis biopsies. Bars are coloured by predictor (blue: condition; green: gender and magenta: age); condition and gender coefficients are read from the primary (left-hand) y-axis while age coefficient is plotted against the secondary (right-hand, magenta) y-axis. Asterisks denote statistical significance after Benjamini–Hochberg correction for multiple testing (\*\**p* value < 0.01). (B) and (C) made in R studios v4.6.1 using ggplot v4.0.3.

Linear regression models were fitted to assess differences in fibre type percentage and Feret diameter between control and FSHD TIRM**^−^** muscle for each fibre type (Type 1, Type 2, hybrid and regenerating fibres). Separate models were fitted for disease condition (FSHD versus control), Ricci score and Lamperti score as the predictor of interest. Each model was adjusted for both age at examination and gender. While control and FSHD TIRM**^−^** samples all originate from the vastus lateralis (except for a single vastus intermedialis in the FSHD cohort), the TIRM**^+^** samples were mainly from gastrocnemius medialis. There were no significant differences between control and FSHD muscle with respect to the percentages of Type I, Type II or Type I/Type II hybrid fibres (Figure 1C).

Due to the WGA staining delimiting the muscle fibres, the Feret diameter was also calculated. There was also no significant change between FSHD and control muscle with respect to the size of Type I or hybrid Type I/Type II myofibres as determined by minimal Feret’s diameter (Figure 1D). However, gender was significantly associated with Type 2 muscle fibre Feret diameter (p < 0.01, Benjamini–Hochberg corrected) (Figure 1D).

### Percentage of regenerating myofibres is increased in both non-inflamed and inflamed muscle in FSHD

We next considered the number of myofibres actively undergoing muscle regeneration by quantifying the percentage of total muscle fibres showing immunolabelling for eMyHC (Figure 2A). A single eMyHC+ muscle fibre was found in one control sample, meaning regeneration was detected in 12.5% (1/8) of healthy controls, with a mean of 0.012 ± 0.033% eMyHC+ myofibres per sample. In TIRM**^−^** muscle biopsies, 54.2% (13/24) contained at least one eMyHC+ myofibre, with a mean of 0.53 ± 1.03% per biopsy. In TIRM**^+^** FSHD muscle, we observed eMyHC+ myofibres in 81.8% (18/22) of samples, with a mean rate of 3.39 ± 7.81% eMyHC+ myofibres per biopsy.

**Figure 2:**
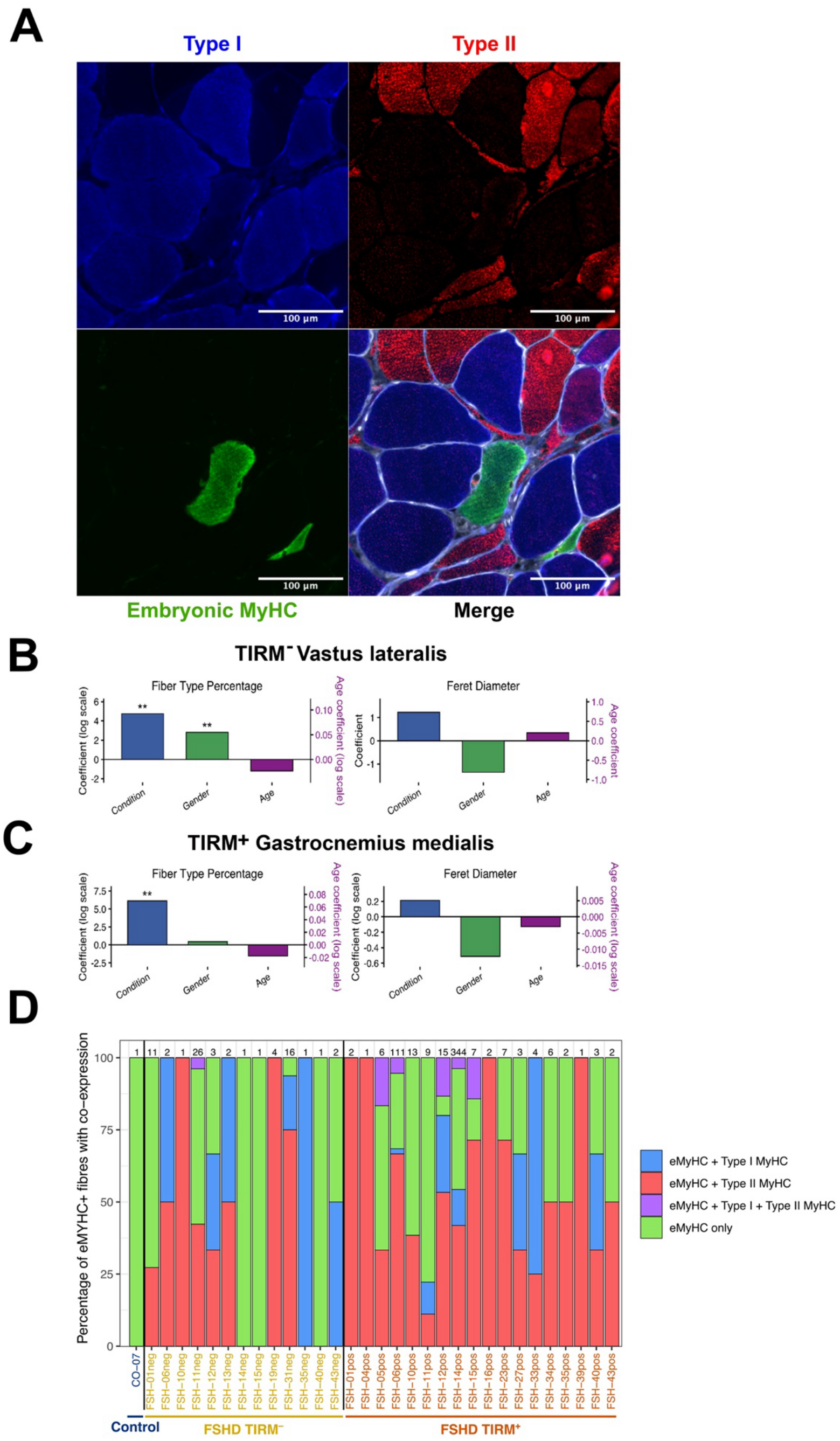
Percentage of regenerating (eMyHC+) myofibres is increased in both non-inflamed and inflamed FSHD muscle. **(A)** Representative image of a non-inflamed (TIRM**^−^**) vastus lateralis muscle section from an FSHD affected-individual, co-immunolabeled to detect Type I (blue), Type II (red), and regenerating eMyHC+ myofibres (green), and stained with wheat germ agglutinin (WGA) to delimit each muscle fibre (white). Scale bar is ∼100 μm. **(B)** Bar plots show standardized regression coefficients (β) from linear models of regenerating fibre percentage (left) and mean Feret diameter of regenerating fibres (right) as a function of condition (FSHD vs. control), individual’s age at examination, and gender for non-inflamed (TIRM**⁻**) vastus lateralis muscle biopsies. **(C)** Bar plots show standardized regression coefficients (β) from linear models of regenerating fibre percentage (left) and mean Feret diameter of regenerating fibres (right) as a function of condition (FSHD vs. control), individual’s age at examination, and gender for inflamed (TIRM**⁺**) gastrocnemius medialis biopsies. Bars are coloured by predictor (blue: condition; green: gender and magenta: age); condition and gender coefficients are read from the primary (left-hand) y-axis while age coefficient is plotted against the secondary (right-hand, magenta) y-axis. Asterisks denote statistical significance after Benjamini–Hochberg correction for multiple testing (\*\**p* value < 0.01). (B) and (C) made in R studios v4.6.1 using ggplot v4.0.3. **(D)** Percentage of eMyHC regenerating muscle fibres that only express eMyHC, or co-express slow type I MyHC and/or Fast type II MyHC in each control and FSHD muscle biopsy. Only biopsies with at least one eMyHC+ myofibre are shown. Total number of eMyHC+ fibres detected per sample is given at the top of each bar. The control and FSHD TIRM**^-^** are vastus lateralis except for one vastus intermedialis (FSH-MR-015). For the TIRM**^+^** muscle biopsies, all were gastrocnemius except for one extensor digitorum longus (FSH-MR-012), one tibialis anterior (FSH-MR-034), two vastus lateralis (FSH-MR-01 and 15), one sartorius (FSH-MR-014) and one rectus femoris (FSH-MR-023).

The statistical models also included regenerating fibre type percentage and Feret diameter between control, FSHD TIRM**^−^** and TIRM**^+^** muscle. In non-inflamed (TIRM**⁻**) vastus lateralis biopsies, FSHD and gender were significantly positively associated with regenerating muscle fibre percentage (p < 0.01, Benjamini–Hochberg corrected). There were no associations with Feret diameter (Figure 2B). In inflamed (TIRM**⁺**) Gastrocnemius medialis samples, FSHD was significantly positively associated with regenerating fibre percentage (p < 0.01, Benjamini–Hochberg corrected). Again, there were no associations with Feret diameter (Figure 2C).

We next determined whether regenerating myofibres co-expressed eMyHC with Type I and/or Type II MyHC in each case (Figure 2D). While there was a large degree of variability between samples, the majority of eMyHC+ myofibres contained only eMyHC or both eMyHC and Type I MyHC (Figure 2D).

Since the non-inflamed TIRM**^−^** and inflamed TIRM**^+^** MRI-guided muscle biopsies originate from the same individual, the muscle fibre type percentage and Feret diameter of Type 1, Type 2, hybrid and regenerating fibres could also be directly compared using a paired t-test or Wilcoxon signed-rank test, depending on data distribution. This analysis revealed that there were no significant differences between FSHD TIRM**⁻** and TIRM**⁺** in the percentage of the fibres types or their Feret diameters (Figure 3, Supplementary Tables 1 - 5).

**Figure 3:**
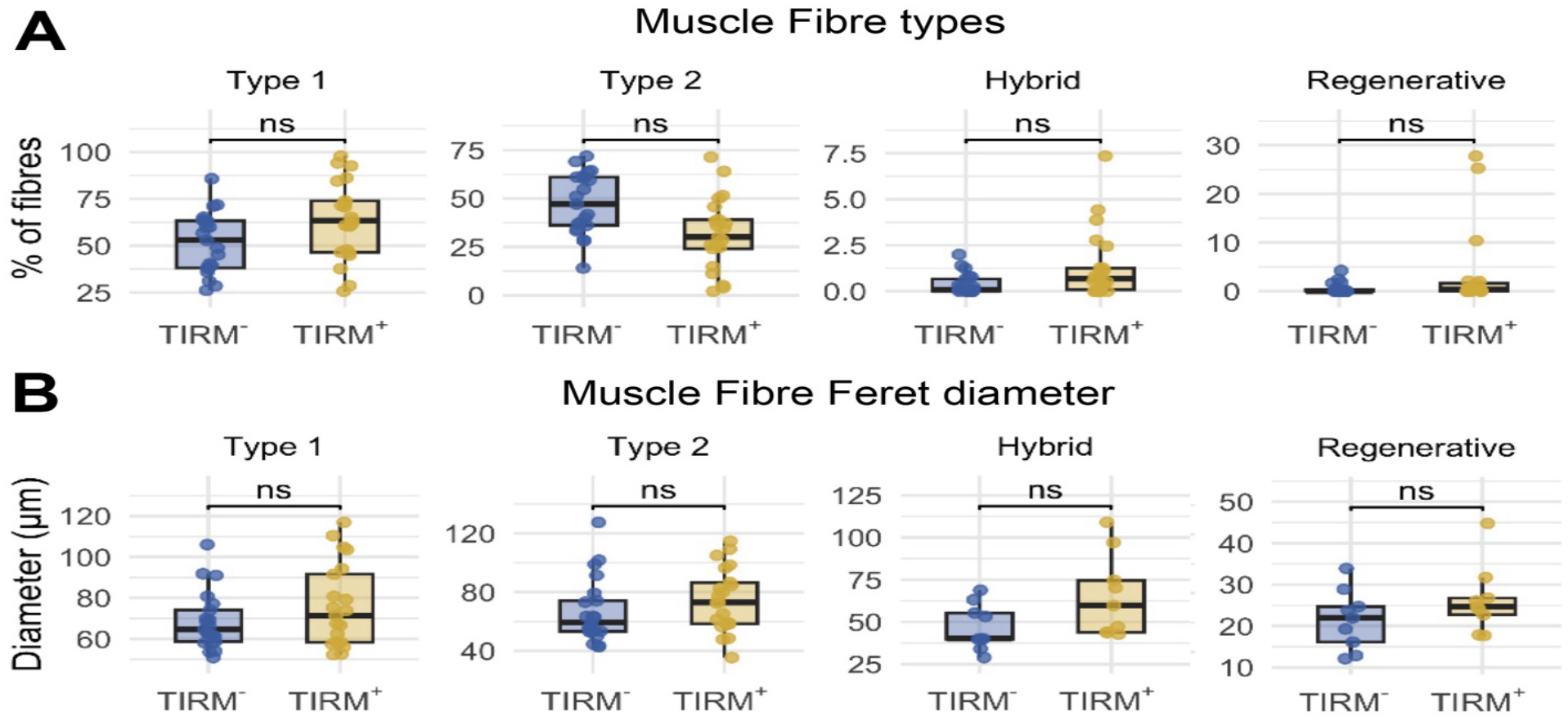
Percentage of regenerating fibres is unchanged between non-inflamed and inflamed FSHD muscles. **(A)** Box plots compare fibre type percentage between non-inflamed (TIRM**⁻:** blue) vastus lateralis and inflamed (TIRM**⁺**: yellow) muscle biopsies from the same FSHD-affected individuals. n = 21 pairs from 21 individuals, since the FSH-MR-013 TIRM^+^ sample had insufficient muscle and we excluded the FSH-MR-019 TIRM**^+^** sample as it was from a Soleus. **(B)** Box plots compare mean Feret diameter between non-inflamed (TIRM**⁻:** blue) vastus lateralis and inflamed (TIRM**⁺**: yellow) biopsies from the same FSHD-affected individuals. n = 21 pairs from 21 individuals for Type 1 and Type 2 muscle fibres. Due to a lack of hybrid and/or regenerating muscle fibres in some biopsies, we only had n = 9 pairs from 9 individuals for hybrid and regenerative muscle fibres. Boxes show median and interquartile range, whiskers extend to 1.5× the interquartile range, and points show individuals. Paired t-tests were used for Type 1 and Type 2 fibre percentages and for all Feret diameters. Wilcoxon signed-rank tests were used for hybrid and regenerating fibre percentages. Asterisks denote statistical significance after Benjamini–Hochberg correction for multiple testing (**p value < 0.01; *p value < 0.05; ns, not significant). Figure made in R studios v4.6.1 using ggplot v4.0.3.

### Inflamed FSHD muscle has more satellite cells

Given the increase in muscle regeneration observed, the number of satellite cells in sequential serial sections from those used for determining the muscle fibre type percentages were used. PAX7 immunolabeling was performed to identify satellite cells, with Hoechst dye to confirm a nuclear localization of the immunosignal, and alongside fluorescently-conjugated WGA to delimit myofibre outlines (Figure 4A). To assess satellite cell number, we modelled PAX7-containing nuclei per myofibre as a function of TIRM status (TIRM**^-^** and TIRM**^+^**, relative to control), age, and gender (Figure 4B). TIRM**^+^** muscle showed a significant increase in PAX7-containing satellite cells per myofibre relative to control (p < 0.01, Benjamini–Hochberg corrected), while TIRM**^-^** muscle biopsies were unchanged (Figure 4B).

**Figure 4:**
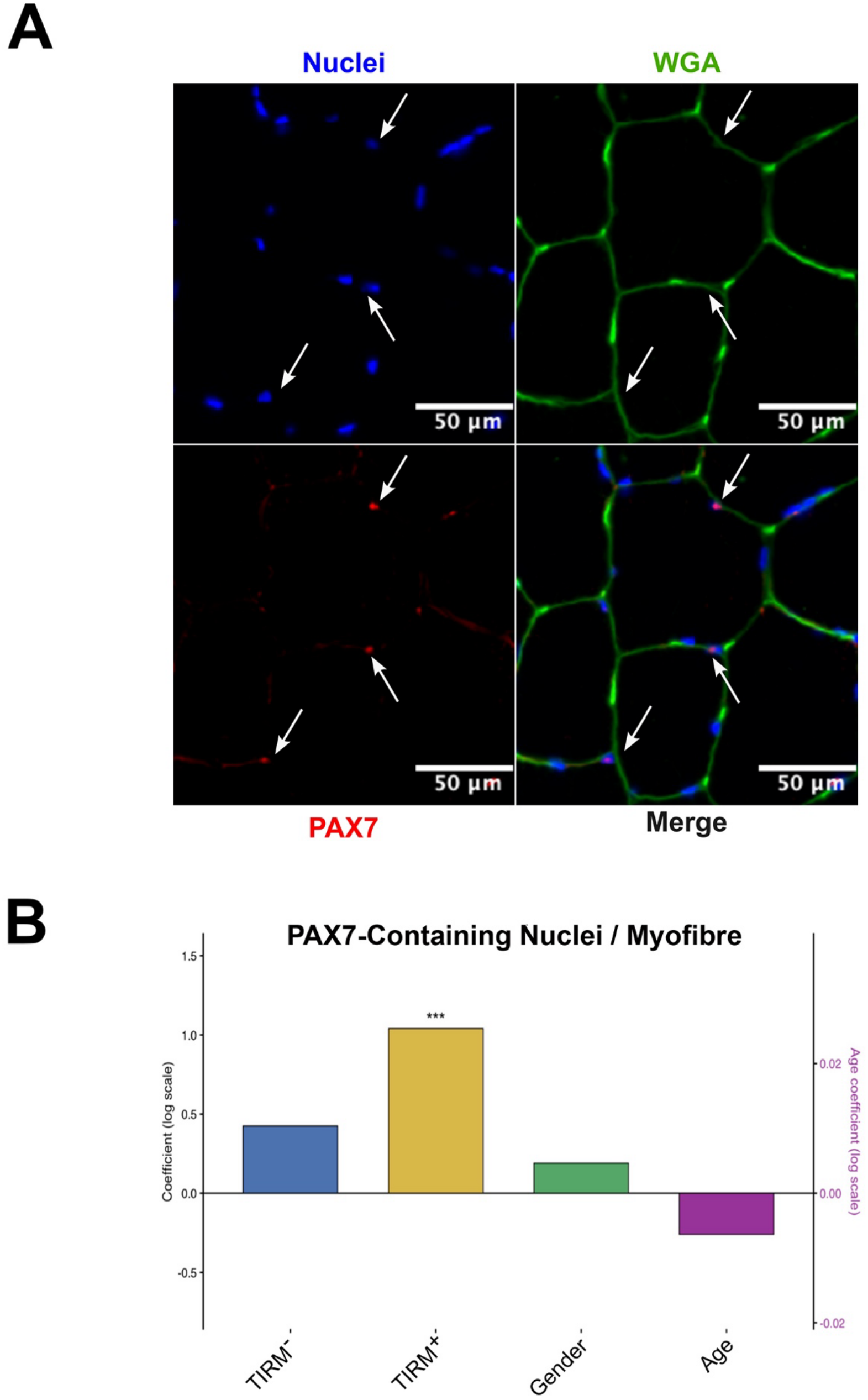
Satellite cell numbers are increased in inflamed FSHD muscle. **(A)** Representative image of non-inflamed FSHD muscle biopsy immunolabeled for PAX7 (red) to identify satellite cells and counterstained with Hoechst33342 (blue) to highlight all nuclei and WGA (green) to delimit myofibres. Scale bar is ∼50 μm. Arrows mark examples of PAX7+ satellite cells. **(B)** Bar plot shows standardized regression coefficients (β) from a linear model of PAX7⁺ nuclei per fibre as a function of TIRM status (TIRM**^-^** or TIRM**^+^**, relative to control), individual’s age at examination, and gender. Bars are coloured by predictor (blue: TIRM**^-^;** yellow: TIRM**^+^**, green: gender and magenta: age). Conditions and gender coefficients are read from the primary (left-hand) y-axis while age coefficient is plotted against the secondary (right-hand, magenta) y-axis. Asterisks denote statistical significance after Benjamini–Hochberg correction for multiple testing (\*\*\**p* value < 0.001). (B) made in R studios v4.6.1 using ggplot v4.0.3.

## Discussion

Our findings show that active muscle regeneration is a feature of both non-inflamed and inflamed FSHD muscle. The presence of regenerating muscle fibres in non-inflamed muscle suggests that even seemingly overtly unaffected FSHD muscle, as determined by TIRM status, is undergoing regeneration in response to focal pathology. Inflamed muscle, determined by TIRM**^+^** status, also has active muscle regeneration. We also found that there were more satellite cells in muscle biopsies from inflamed, but not non-inflamed, FSHD muscle.

It is likely that TIRM**^-^** muscles are in an early stage of pathology and may later progress to enter an inflammatory TIRM**^+^** state, with inflammation usually acting as an accelerant to muscle wasting and weakness. Enhanced regeneration and more satellite cells in inflamed muscle is also observed in inflammatory myopathies such as polymyositis, dermatomyositis and Inclusion body myositis (Deprez et al., 2023; Park et al., 2020). Interestingly, we previously reported have DUX4 levels increase during muscle regeneration in the D4Z4-2.5 mouse model of FSHD, transgenic for a human D4Z4 genomic locus from an FSHD-affected individual (Knopp et al., 2016). In addition, in a *bioRxiv* preprint, the Emerson group recently showed that muscle xenografts from FSHD-affected individuals are immunogenic (Daman et al., 2023). They used a sophisticated mouse model enabling co-engraftment of human hematopoietic stem cells to selectively expand human innate immune lineages, together with grafting FSHD or control myoblasts into the tibialis anterior muscle. The FSHD xenografts contained abundant human macrophages and B cells and expressed early complement genes, and so were more immunogenic than those formed from myoblasts from unaffected relatives. Importantly, some of the FSHD muscle xenografts also underwent immune donor dependent muscle fibre turnover (Daman et al., 2023). This is consistent with elevated expression of immune, complement pathway and inflammatory genes and signs of inflammatory response with membrane attack complex and MHC I expression in FSHD muscle biopsies (Hubregtse et al., 2024; Wang et al., 2019). Together, this implies that muscle regeneration may cause an increase in *DUX4* expression that by then activating its many target genes, elicits an immune response that causes more damage and so amplifies the regenerative response.

Our data is consistent with previous reports of higher levels of muscle regeneration in FSHD (Arahata et al., 1995; Banerji et al., 2020; Hubregtse et al., 2024). An early study qualitatively reported histological signs of muscle regeneration in 67% (12/18) biceps brachii biopsies from FSHD-affected individuals (Arahata et al., 1995). Our previous study, and a more recent publication, have demonstrated elevated levels of muscle regeneration in FSHD muscle biopsies through immunolabeling of developmental MyHC isoforms (Banerji et al., 2020; Hubregtse et al., 2024). We found ongoing regeneration in 77% of FSHD quadriceps biopsies with a mean of 0.48% devMyHC+ myofibres, and in 91% of tibialis anterior biopsies with a mean of 1.72% devMyHC+ myofibres (Banerji et al., 2020). Additionally, the number of regenerating myofibres positively correlated with histological assessment of pathological severity. Hubregtse et al. also reported an increase in the number of regenerating myofibres in FSHD, reporting an average of 0.017% eMyHC+ myofibres in FSHD1 muscle biopsies compared to 0.001% in control, also with a positive correlation to histological pathology grade (Hubregtse et al., 2024). Muscle regeneration has also been examined in vastus lateralis samples from FSHD-affected individuals before and after a 24-week period of intense exercise training compared to non-exercised controls. The number of devMyHC+ myofibres did not change in response to exercise, however the percentage of regenerating fibres in each group at each timepoint ranged from 0.06 – 0.36%, which was reported to be higher than would be expected in healthy muscle (Horwath et al., 2025).

We observed no increase in satellite cell numbers in TIRM**^−^** FSHD muscle, despite the increase in regenerating myofibres. This is in line with a previous study reporting no difference in satellite cell numbers in the vastus lateralis of 10 FSHD-affected individuals compared to controls (Statland et al., 2015). While these muscles were not examined/selected for by MRI, the majority were ranked low by pathology score, so consistent with our finding that TIRM**^−^** FSHD muscles contain similar numbers of satellite cells to controls. There was an increase in satellite cell numbers in TIRM**^+^** FSHD muscle.

We have previously reported transcriptomic analyses of RNA-sequencing data from these same biopsy samples (Banerji et al., 2023; Engquist et al., 2024a; Engquist et al., 2024b), and our findings are consistent with an increase in gene expression pertaining to myoblast/myocyte activity in inflamed FSHD muscle (Engquist et al., 2024a). These transcriptomic analyses also revealed an increase in gene expression relating to FAP cells, and a decrease in gene expression pertaining to mitochondrial function and biogenesis, in TIRM**^−^** FSHD muscle compared to controls (Engquist et al., 2024b). Both of these changes have also been identified by others as characteristics of DUX4 expression and/or FSHD muscle (Banerji et al., 2019; Bosnakovski et al., 2017a; Bosnakovski et al., 2022; Bosnakovski et al., 2020; Heher et al., 2022; Laoudj-Chenivesse et al., 2005; Turki et al., 2012; van den Heuvel et al., 2022). If metabolic dysfunction is a global feature of FSHD muscle, then the increased regeneration in non-inflamed FSHD muscle may be a response to damage caused by underlying mitochondrial stress. There is also probably a relationship between increased regeneration and widespread FAP mis-regulation in FSHD. Similarly to satellite cells, FAPs typically are quiescent in homeostatic muscle but activate in response to injury and play an important supporting role during muscle regeneration (Wosczyna et al., 2019). If low-level but persistent regeneration is occurring even in seemingly less affected FSHD muscle, this may continually trigger FAP cell activation and/or prevent FAP quiescence, leading an accumulation. Certainly, a transient burst of DUX4 in early life in the iDUX4pA;HSA mouse model causes a persistent change in the FAP population and later regenerative ability (Bosnakovski et al., 2022).

Finally, we did not find any change in slow, fast or hybrid fibre types between control and TIRM**^−^** FSHD muscle biopsies from the vastus lateralis but the variation even between healthy individuals was wide, as previously reported e.g. (Horwath et al., 2021). We did also immunolabel specifically to identify fast IIX muscle fibre types but detected very few, again consistent with the previous reports, were the mean type IIX fibre content was 0.1% in vastus lateralis (Horwath et al., 2021). Since we detected so few fast IIX myofibres, the vast majority of fast fibres are type IIA in this study.

In summary, this work provides insight into satellite cell numbers and ongoing regenerative myogenesis in FSHD. Both non-inflamed and inflamed FSHD muscle demonstrate increased levels of ongoing muscle regeneration. Enhanced regeneration in non-inflamed FSHD muscle suggests that focal pathology elicits myofibre regeneration before detectable MRI abnormalities. We also observe more PAX7+ nuclei in inflamed TIRM^+^ FSHD muscle, indicative of increased number of satellite cells in muscle actively undergoing pathological changes.

## Supporting information

Engquist et al Supplemental data

## Acknowledgements

We would like to thank the FSHD-affected individuals and non-affected individuals who generously donated samples. Antibodies were obtained from the Developmental Studies Hybridoma Bank, created by the NICHD of the NIH and maintained at The University of Iowa, Department of Biology, Iowa City, IA 52242.

## Author contributions

PSZ and ENE conceived and planned the study. AG, LABJ and BGMvE undertook the clinical assessments and muscle biopsies. ENE performed the experiments and ENE, DP, CRSB and PSZ performed analysis. ENE and PSZ wrote the manuscript, with input from all authors.

