## Supplementary material for "Muscle regeneration is elevated in both non-inflamed and inflamed muscles in FSHD": Engquist et al Supplemental data

### Supplementary Information

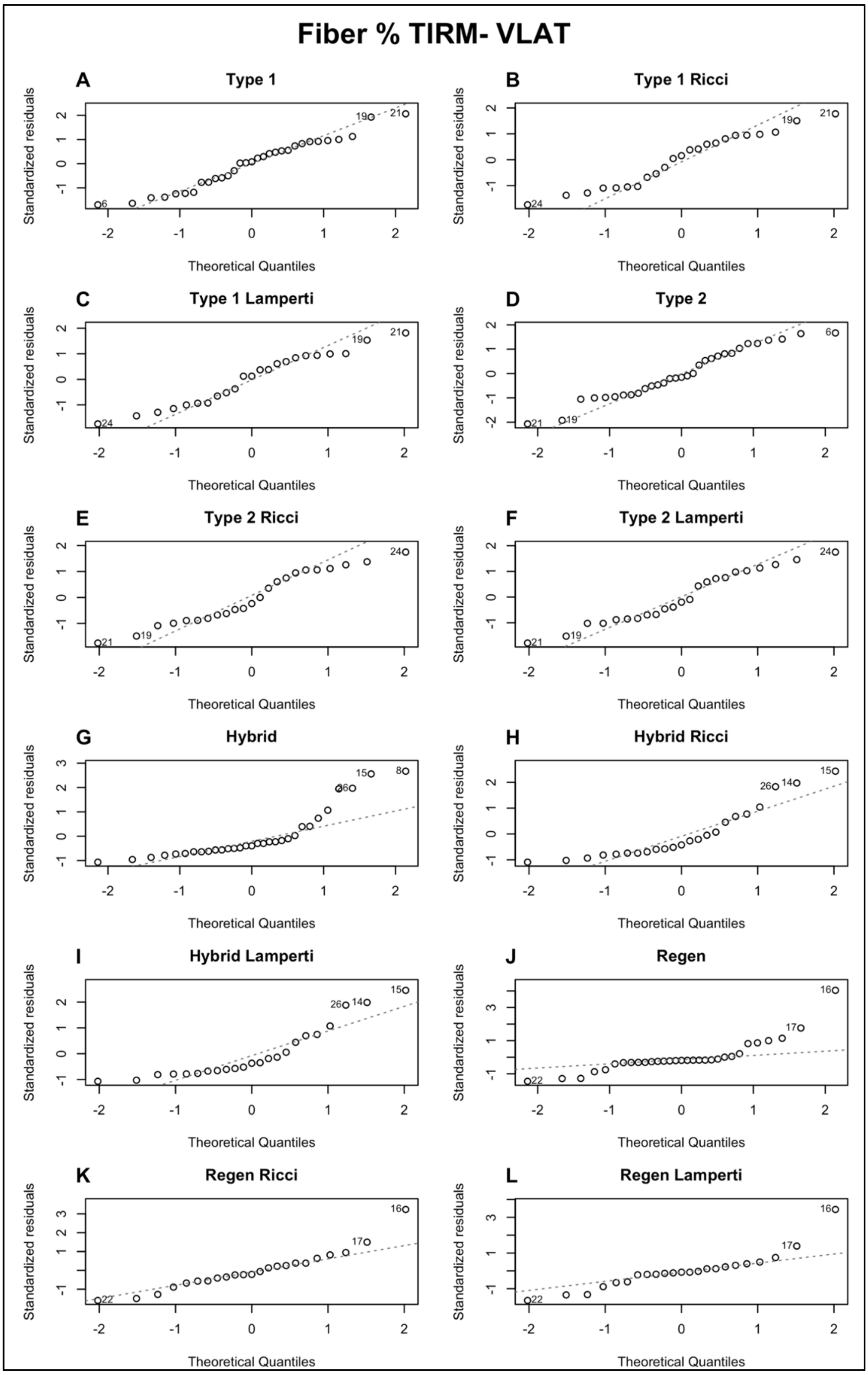


**Supplemental Figure 1: Residual diagnostics for regression models of muscle fibre percentages in $TIRM^{-}$ vastus lateralis**

Normal Q-Q plots of regression residuals for fibre percentage in TIRM- VLAT. A-L, Normal quantile-quantile plots of standardized residuals from linear regression models of the percentage of Type 1 (A-C), Type 2 (D-F), hybrid (G-I) and regenerating (J-L) fibres, shown for the condition and the Ricci and Lamperti scores for each fibre type. Points show individual standardized residuals plotted against theoretical quantiles of a standard normal distribution, and the dashed line indicates the expected distribution under normality.

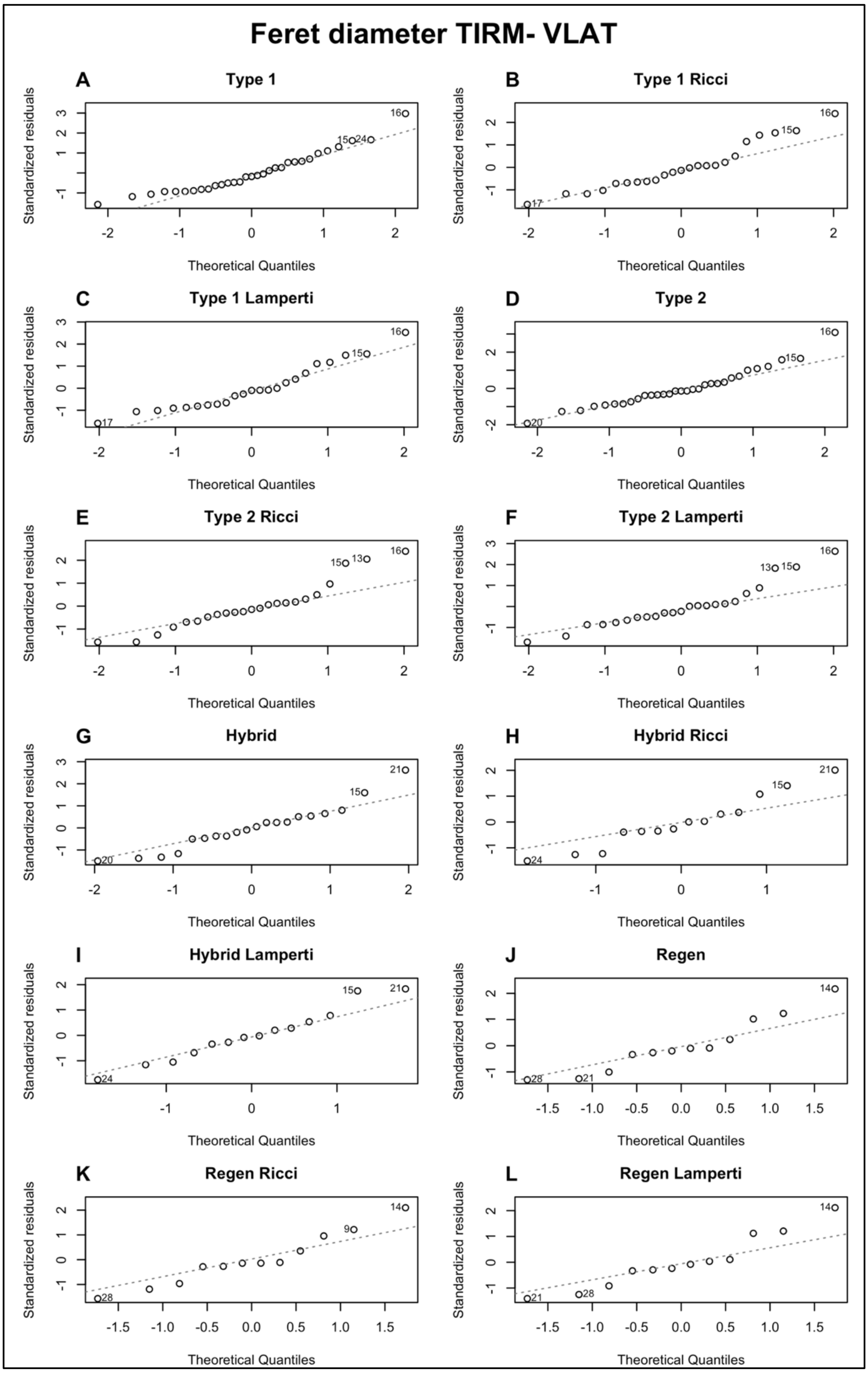


**Supplemental Figure 2: Residual diagnostics for regression models of muscle fibre Feret diameter in TIRM- VLAT**

Normal Q-Q plots of regression residuals for fibre Feret diameter in $TIRM^-$ VLAT. A-L, Normal quantile-quantile plots of standardized residuals from linear regression models of the percentage of Type 1 (A-C), Type 2 (D-F), hybrid (G-I) and regenerating (J-L) fibres, shown for the condition and the Ricci and Lamperti scores for each fibre type. Points show individual standardized residuals plotted against theoretical quantiles of a standard normal distribution, and the dashed line indicates the expected distribution under normality.

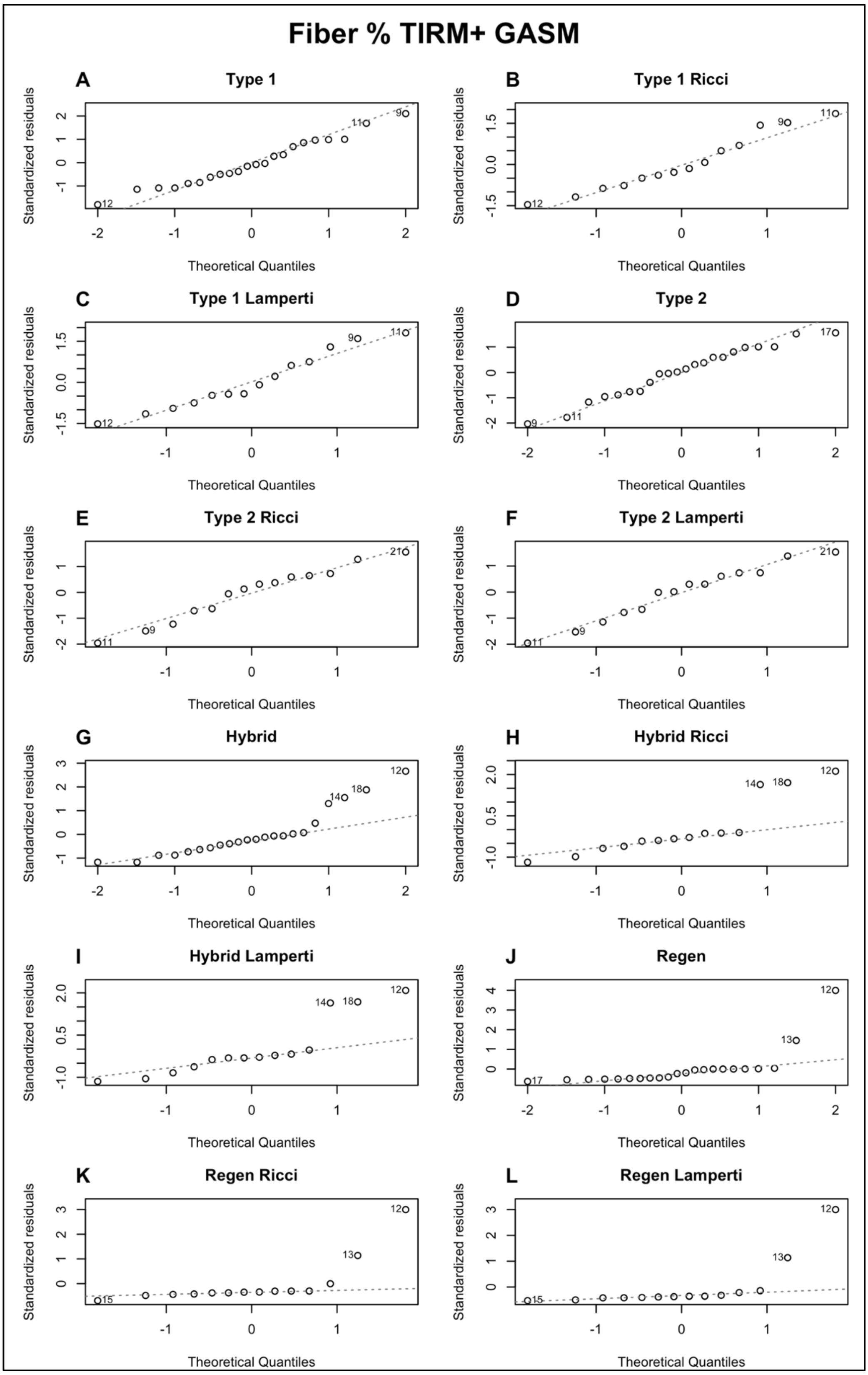


**Supplemental Figure 3: Residual diagnostics for regression models of muscle fibre percentage in $TIRM^+$ gastrocnemius medialis**

Normal Q-Q plots of regression residuals for fibre % in TIRM+ GASM. A-L, Normal quantile-quantile plots of standardized residuals from linear regression models of the percentage of Type 1 (A-C), Type 2 (D-F), hybrid (G-I) and regenerating (J-L) fibres, shown for the condition and the Ricci and Lamperti scores for each fibre type. Points show individual standardized residuals plotted against theoretical quantiles of a standard normal distribution, and the dashed line indicates the expected distribution under normality.

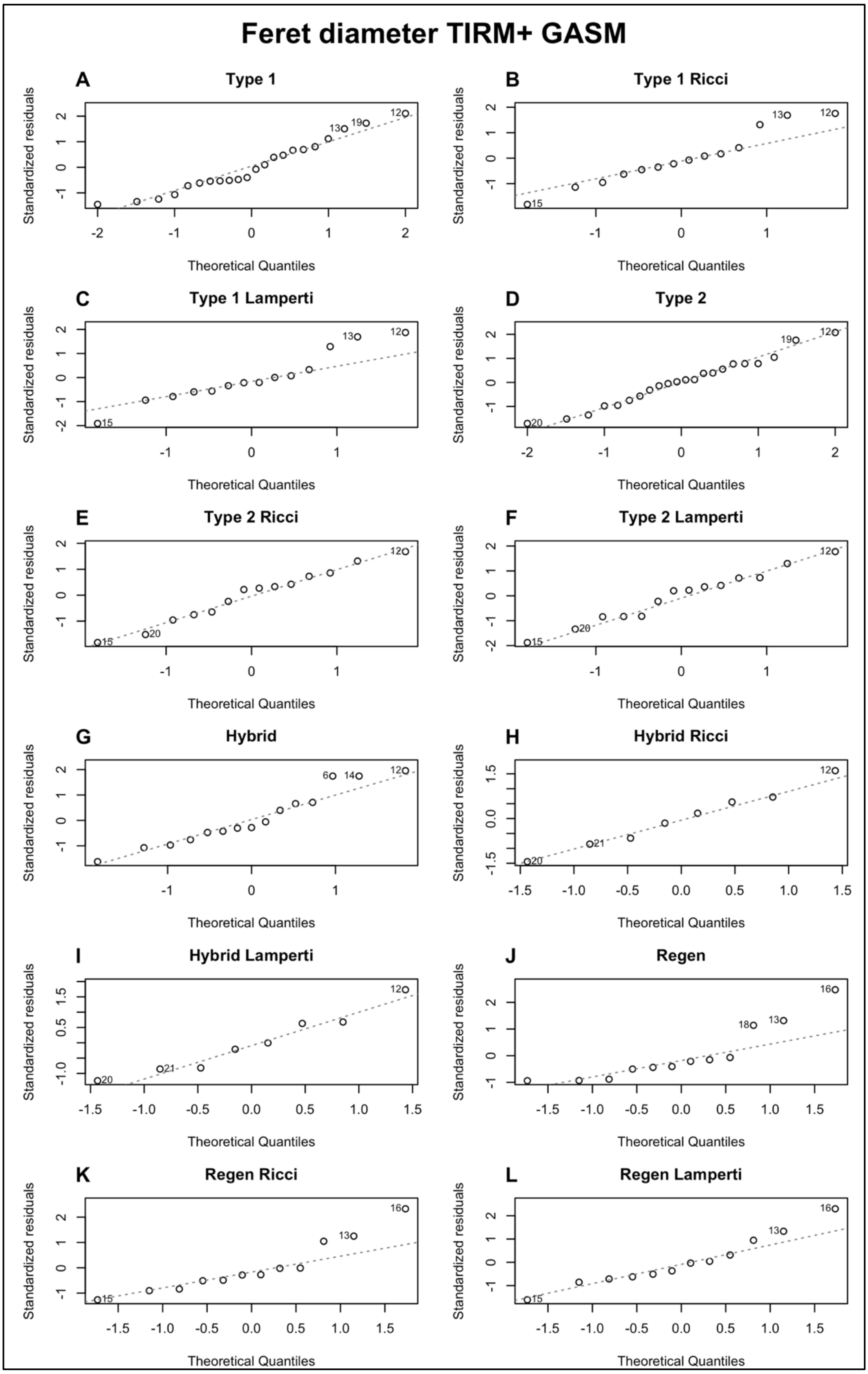



**Supplemental Figure 4: Residual diagnostics for regression models of muscle fibre Feret diameter in TIRM+ gastrocnemius medialis**

Normal Q-Q plots of regression residuals for muscle fibre Feret diameter in TIRM+ GASM. A-L, Normal quantile-quantile plots of standardized residuals from linear regression models of the percentage of Type 1 (A-C), Type 2 (D-F), hybrid (G-I) and regenerating (J-L) fibres, shown for the condition and the Ricci and Lamperti scores for each fibre type. Points show individual standardized residuals plotted against theoretical quantiles of a standard normal distribution, and the dashed line indicates the expected distribution under normality.

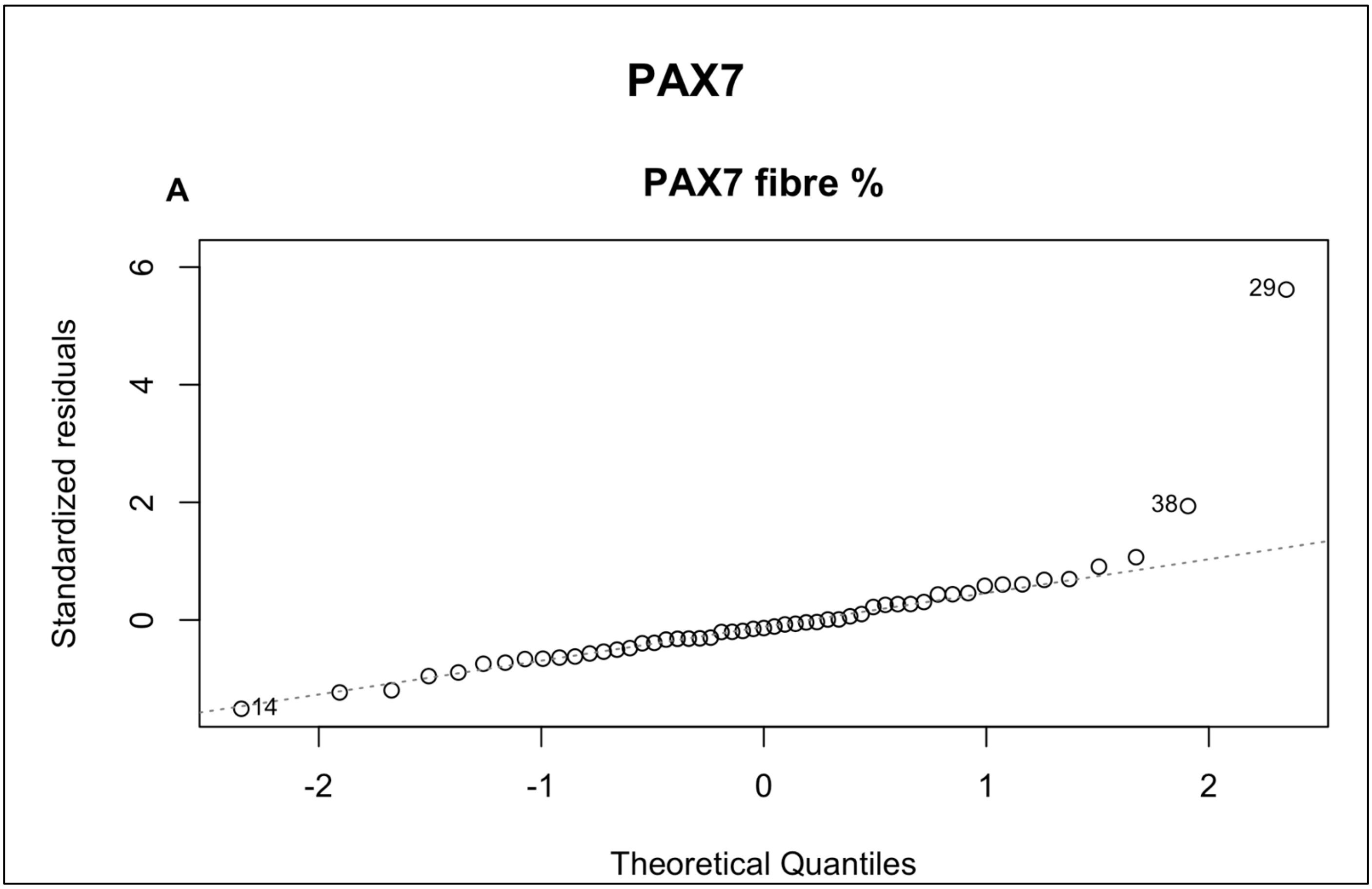


**Supplemental Figure 5: Residual diagnostics for the regression model of PAX7-positive fibre percentage**

Normal Q-Q plot of regression residuals for PAX7. Normal quantile-quantile plot of standardized residuals from the linear regression model of PAX7 fibre percentage. Points show individual standardized residuals plotted against theoretical quantiles of a standard normal distribution, and the dashed line indicates the expected distribution under normality.

#### Supplemental Table 1: Shapiro Wilks test results

| Regression Analysis Type | P value | Type 1 | Type 2 | Hybrid | Regen |
|---|---|---|---|---|---|
| **Fiber % TIRM-** | Condition | 0.226 | 0.187 | < 0.001 | < 0.001 |
| | Ricci | 0.247 | 0.205 | 0.003 | 0.074 |
| | Lamperti | 0.309 | 0.266 | 0.002 | 0.002 |
| **Feret diameter TIRM-** | Condition | 0.078 | 0.177 | 0.256 | 0.292 |
| | Ricci | 0.266 | 0.090 | 0.738 | 0.480 |
| | Lamperti | 0.130 | 0.039 | 0.884 | 0.456 |
| **Fiber % TIRM+** | Condition | 0.748 | 0.527 | 0.004 | < 0.001 |
| | Ricci | 0.812 | 0.857 | 0.012 | < 0.001 |
| | Lamperti | 0.882 | 0.900 | 0.010 | < 0.001 |
| **Feret diameter TIRM+** | Condition | 0.411 | 0.869 | 0.945 | 0.023 |
| | Ricci | 0.409 | 0.851 | 0.967 | 0.041 |
| | Lamperti | 0.282 | 0.744 | 0.715 | 0.256 |
| **PAX7** | Condition P value | < 0.001 | - | - | - |

#### Supplemental Table 2: Regression Analysis for Risk Score of $TIRM^{-}$ vastus lateralis

| Measure | Fiber Type | Predictor | Estimate | p value | P value Adjusted |
|---|---|---|---|---|---|
| Feret Diameter | Hybrid | Ricci | 6.08 | 0.11 | 0.43 |
| | | Lamperti | 5.46 | 0.05 | 0.41 |
| | Type 1 | Ricci | 1.54 | 0.31 | 0.75 |
| | | Lamperti | 0.19 | 0.87 | 0.95 |
| | Type 2 | Ricci | 3.54 | 0.07 | 0.41 |
| | | Lamperti | 0.02 | 0.25 | 0.74 |
| Fiber Type % | Hybrid | Ricci | -0.09 | 0.63 | 0.92 |
| | | Lamperti | 0.01 | 0.95 | 0.95 |
| | Type 1 | Ricci | 0.97 | 0.65 | 0.92 |
| | | Lamperti | 0.49 | 0.76 | 0.92 |
| | Type 2 | Ricci | -1.18 | 0.58 | 0.92 |
| | | Lamperti | -0.63 | 0.70 | 0.92 |

#### Supplemental Table 3: Regression Analysis for Risk Score of $TIRM^-$ vastus lateralis and $TIRM^+$ gastrocnemius medialis for Regenerative tissues

| Measure | Tissue | Predictor | Estimate | P value | P value Adjusted |
|---|---|---|---|---|---|
| Feret Diameter | $TIRM^+$ GASM | Ricci | -0.01 | 0.90 | 0.90 |
| | | Lamperti | -1.69 | 0.46 | 0.90 |
| | $TIRM^-$ VLAT | Ricci | -0.26 | 0.89 | 0.90 |
| | | Lamperti | 0.36 | 0.77 | 0.90 |
| Fiber Type % | $TIRM^+$ GASM | Ricci | -0.32 | 0.79 | 0.90 |
| | | Lamperti | -0.05 | 0.86 | 0.90 |
| | $TIRM^-$ VLAT | Ricci | 0.22 | 0.05 | 0.19 |
| | | Lamperti | 0.29 | 0.04 | 0.19 |

#### Supplemental Table 4: Regression Analysis for Risk Score of $TIRM^+$ gastrocnemius medialis

| Measure | Fiber Type | Predictor | Estimate | p value | P value Adjusted |
|---|---|---|---|---|---|
| Feret Diameter | Hybrid | Ricci | -2.69 | 0.63 | 0.76 |
| | | Lamperti | -2.83 | 0.55 | 0.76 |
| | Type 1 | Ricci | -2.71 | 0.40 | 0.76 |
| | | Lamperti | -2.69 | 0.30 | 0.76 |
| | Type 2 | Ricci | -2.51 | 0.45 | 0.76 |
| | | Lamperti | -2.41 | 0.37 | 0.76 |
| Fiber Type % | Hybrid | Ricci | 0.04 | 0.83 | 0.91 |
| | | Lamperti | 0.00 | 0.98 | 0.98 |
| | Type 1 | Ricci | 1.89 | 0.49 | 0.76 |
| | | Lamperti | 1.27 | 0.57 | 0.76 |
| | Type 2 | Ricci | -1.62 | 0.50 | 0.76 |
| | | Lamperti | -1.22 | 0.53 | 0.76 |

**Supplemental Table 5: metrics for the TIRM+ gastrocnemius medialis**

| Metric | | Ctrl | FSHD |
|---|---|---|---|
| Sample Size | | 8 | 14 |
| age at exam mean | | 36 | 49 |
| age at exam min | | 27 | 36 |
| age at exam max | | 63 | 63 |
| no. of male | | 6 | 4 |
| no. of female | | 2 | 10 |
| percentage male | | 75.0 | 28.6 |
| percentage female | | 25.0 | 71.4 |
| % Fibre | type1 mean | 60.1 | 61.4 |
| | type1 min | 46.2 | 25.6 |
| | type1 max | 76.3 | 97.9 |
| | type2 mean | 39.5 | 34.7 |
| | type2 min | 23.7 | 2.1 |
| | type2 max | 53.4 | 71.4 |
| | hybrid mean | 0.4 | 1.0 |
| | hybrid min | 0.2 | 0.4 |
| | hybrid max | 1.8 | 3.9 |
| | regen mean | 0.0 | 3.0 |
| | regen min | 0.1 | 0.1 |
| | regen max | 0.1 | 25.3 |
| Feret Diameter | type1 mean | 62.7 | 81.6 |
| | type1 min | 54.4 | 52.3 |
| | type1 max | 72.6 | 117.0 |
| | type2 mean | 60.3 | 79.1 |
| | type2 min | 49.4 | 47.9 |
| | type2 max | 69.5 | 114.8 |
| | hybrid mean | 50.5 | 71.8 |
| | hybrid min | 36.6 | 42.8 |
| | hybrid max | 63.4 | 109.0 |
| | regen mean | 15.1 | 26.7 |
| | regen min | 15.1 | 7.8 |
| | regen max | 15.1 | 63.6 |
